# Remodeling endoplasmic reticulum exit sites with brain-specific estrogen reduces SNc dopaminergic neuron loss in transgenic β2* nAChR-upregulated male parkinsonian mice

**DOI:** 10.64898/2026.12.17.774937

**Authors:** Roger C. Garcia, Gauri Pandey, Laasya Kunam, Tan Nguyen, Mihert Zenebe, Anjileen Ali, Ella Tee, Kian Golbarani, Katelyn Sullivan, Rahul Srinivasan

## Abstract

Parkinson’s disease (PD) is a rapidly growing neurodegenerative disorder, and there remains an unmet need for disease-modifying therapies. We previously showed that upregulation of β2 subunit-containing (β2*) neuronal nicotinic acetylcholine receptors (nAChRs) reduces endoplasmic reticulum (ER) stress in dopaminergic (DA) neurons and is neuroprotective only in female 6-hydroxydopamine (6-OHDA)-lesioned mice. In contrast, this manipulation did not protect DA neurons in male 6-OHDA mice and lost its neuroprotective properties in estrogen-depleted females. Therefore, we hypothesized that neuroprotection via β2* nAChR upregulation in males requires adequate levels of estrogen in the brain, which can be achieved through exogenous supplementation. To test this hypothesis, we exogenously administered the brain-selective estrogen precursor molecule, 10β,17β-dihydroxyestra-1,4-dien-3-one (DHED), to male 6-OHDA-induced parkinsonian transgenic mice that possess genetic mutations for constitutive upregulation of β2* nAChRs (called β2-upregulated mice). In these mice, DHED caused Sec24D-ERES remodeling in substantia nigra pars compacta (SNc) DA neurons, which was accompanied by reduced SNc DA neuron loss, suppressed SNc astrocyte reactivity, and increased autophagic flux. Together, these data show that the combination of brain-selective estrogen and β2* nAChR upregulation in male mice recapitulates neuroprotective properties previously observed only in female mice. Our findings have important implications for developing novel and effective disease modifying therapeutic formulations for male and female PD patients.

## Introduction

Parkinson’s disease (PD) is one of the fastest growing neurological disorders worldwide and is marked by progressive degeneration of substantia nigra pars compacta (SNc) dopaminergic (DA) neurons, which serves as the principal pathological driver of its characteristic motor symptoms (Tanner and Ostrem 2024). However, no clinically approved therapies have been shown to halt or slow this neurodegenerative process (Shalash et al. 2026; Armstrong and Okun 2020). Current pharmacologic and surgical treatments primarily alleviate symptoms without modifying disease progression (Eijsvogel et al. 2026). For this reason, identifying drugs that preserve SNc DA neurons by attenuating known pathogenic cellular processes is critical for developing effective disease-modifying PD therapies (Leiter, Mahlknecht, and Poewe 2026).

Endoplasmic reticulum (ER) stress is an established major cellular pathology, leading to neuron loss in PD as well as other neurodegenerative disorders (Lindholm, Wootz, and Korhonen 2006; Singh et al. 2024; Chen et al. 2026; Mercado et al. 2016) In this context, we have shown that upregulation of β2 subunit-containing (β2*) nAChRs, and consequent increases in Sec24D-containing ER exit-site (ERES) formation can be achieved either through pharmacologic chaperoning with the smoking cessation drug, cytisine (Zarate et al. 2021) or by using transgenic mice, herein called β2-upregulated mice, that possess mutations in ER exit and retention motifs within the M3-M4 cytoplasmic loop of β2 nAChR subunits (Srinivasan et al. 2011; Pandey et al. 2026). Importantly, regardless of whether pharmacological or genetic methods are used to upregulate β2* nAChR, the consequent upregulation of Sec24D-containing ERES is consistently associated with reduced ER stress and neuroprotection in the 6-hydroxydopamine (6-OHDA) mouse model of parkinsonism (Zarate et al. 2021; Zarate et al. 2025; Pandey et al. 2026). Taken together, these studies suggest a mechanistic link between Sec24D-ERES remodeling in SNc DA neurons and neuroprotection in parkinsonian mice.

Interestingly, we have observed that neuroprotection with cytisine and in β2-upregulated mice only occurs in females, while males paradoxically display worse neurodegeneration (Zarate et al. 2021; Zarate et al. 2025; Pandey et al. 2026). In addition, estrogen depletion in female mice by either ovariectomy or treatment with the aromatase inhibitor letrozole abolishes the neuroprotective effect of cytisine (Zarate et al. 2025). These findings suggest that β2* nAChR upregulation, ERES remodeling and consequent neuroprotection in female mice critically depend on estrogen. Therefore, in this study, we assess the extent to which a brain-specific 17β-estradiol precursor molecule, 10β,17β-dihydroxyestra-1,4-dien-3-one (DHED) (Prokai et al. 2015) remodels ERES in SNc DA neurons of male β2 upregulated transgenic mice, thereby exerting neuroprotection in a unilateral 6-OHDA mouse model of parkinsonism. Our results reveal that DHED exposure to male transgenic mice results in a remodeling of Sec24D-containing ERES within SNc DA neurons and is neuroprotective against 6-OHDA-induced neurodegeneration. Taken together, our findings have important implications for the development of novel combinations of drugs capable of upregulating β2* nAChRs along with brain-specific estrogen analogs as an effective approach to slow down the progression of PD in men.

## Materials and methods

### Mice

This study utilizes β2-upregulated transgenic male mice in a C57BL/6J background, previously created by us (Pandey et al. 2026). Experiments were conducted in accordance with all relevant ethical regulations for animal testing and research, as approved by the Texas A&M University Institutional Animal Care and Use Committee under protocol #2025-0204. Two- to three-month old male mice were used for all experiments. Mice were housed with wildtype (WT) littermates in ventilated cages and maintained on a 12-hour light-dark cycle, and food and water were provided *ad libitum*.

### Genotyping

Mice were genotyped between 12 and 17 days of age as previously described (Pandey et al. 2026). Briefly, PCR amplification was conducted using LongAmp Taq Master Mix (New England Biolabs). Primer sequences were as follows: For WT littermates, forward primer was 5’ CGTCACTAGCGTGTGTGTGC 3’ and reverse primer was 5’ TCACGTTCCCGCTGGCGCCT 3’, which amplifies a 178 bp region. For β2-upregulated transgenic mice, forward primer was 5’ CGCTTGCGAGCGGCCCAGGC 3’ and reverse primer was 5’ CCTTGGTACTCACACTCTGGT 3’, which amplifies a 265 bp region. Since we previously did not observe any differences in neuroprotection or ERES upregulation in SNc DA neurons between heterozygous (het) and homozygous (hom) transgenic mice (Pandey et al. 2026), experiments in this study combined het and hom male mice into a single experimental group.

### Stereotaxic surgeries

All surgeries were performed on two- to three-month old mice under deep, general anesthesia using isoflurane dispensed from a SomnoSuite Low Flow Anesthesia System (Kent Scientific, Torrington, CT), and craniotomies were performed as previously described (Zarate et al. 2023; Ayala et al. 2024). All stereotaxic injections were performed post-craniotomy using a beveled glass injection pipette attached to a Hamilton 1702 25 μl gastight syringe (Millipore Sigma, cat # 20977) and administered using a QSI Dual Microliter Syringe Pump (Stoelting, cat # 53325). For experiments using the 6-OHDA mouse model, 10 μg of 6-OHDA was injected into the right DLS using the following coordinates: 0.8 mm anterior to bregma, 2.0 mm lateral to midline, and 2.4 mm ventral to the pial surface. The injection pipette was left in place for five minutes after injection, then gradually withdrawn. Surgical wounds were closed with tissue adhesive (Vetbond).

### DHED administration

Male transgenic β2-upregulated and WT littermate mice received alternate day intraperitoneal (i.p.) injections of either corn oil and 1% DMSO (vehicle group) or 0.1 mg/kg DHED in corn oil and 1% DMSO (DHED group). For 6-OHDA experiments, DHED administration began seven days prior to 6-OHDA injection. For all experiments, DHED administration continued throughout the entire experimental timeline.

### Apomorphine rotations

Apomorphine-induced rotational behavior was assessed as previously described (Zarate et al. 2021; Zarate et al. 2025; Ayala et al. 2024; Pandey et al. 2026). Prior to testing, mice were individually housed in 5-gallon buckets for a 15-minute acclimation period. Mice then received an intraperitoneal (i.p.) injection of apomorphine (0.5 mg/kg; Sigma, cat# 1041008) dissolved in 0.9% saline. Rotational behavior was subsequently recorded over 15 minutes, during which contralateral rotations were quantified for each animal. Ethovision XT software (Noldus, Leesburg, VA) was used for analysis, with arena diameter, trial parameters, and detection settings held constant across all mice and testing sessions.

### Immunostaining

Mice were deeply anesthetized with isoflurane and transcardially perfused with PBS, followed immediately by 10% formalin (VWR, cat# 100496-506). Extracted brains were post-fixed in 10% formalin at 4°C for 48 hours, then transferred to 30% sucrose in PBS (Sigma, cat# S7903) for cryoprotection over an additional 48 hours. Coronal sections (40 μm) were cut using a Leica CM1850 cryostat (Leica, Deer Park, IL) and stored in 0.01% sodium azide in PBS (Sigma, cat# S2002). To preserve rostrocaudal orientation, midbrain sections were collected sequentially into 48-well plates.

For immunofluorescence, sections were washed twice in PBS (5 minutes per wash), then simultaneously permeabilized and blocked in 0.5% Triton X-100 (Sigma, cat# X100) and 10% normal goat serum (NGS; Abcam, cat# ab7481, RRID: AB_2716553) for 45 minutes at room temperature with constant agitation. Primary antibodies were applied in 0.05% Triton X-100 + 1% NGS in PBS and incubated overnight at 4°C. The following day, sections were incubated with appropriate secondary antibodies in 0.05% Triton X-100 + 1% NGS in PBS for 1 hour at room temperature. Sections were then mounted onto glass slides using PBS and coverslips were applied with fluoromount (Diagnostic Biosystems, cat# K024). Slides were stored at 4°C prior to imaging. Primary antibodies used were as follows: chicken anti-TH (1:2000; Abcam, cat # ab76442, RRID: AB_1524535), rabbit anti-Sec24D (1:1000; ThermoFisher, cat # PA5-65793, RRID: AB_2662256), rabbit anti-LC3B (1:1000; Abcam, cat# ab192890, RRID:AB_2827794), mouse anti-p62 (1:1000; Abcam, cat# ab56416, RRID:AB_945626), rabbit anti-LAMP1 (1:1000; Abcam, cat # ab24170, RRID:AB_775978), mouse anti-GFAP (1:1000; ThermoFisher, cat # 14-9892-82, RRID: AB_10598206), rabbit anti-IBA1 (1:1000; Abcam, Cat# ab178846, RRID:AB_2636859). Secondary antibodies used included goat anti-chicken Alexa Fluor 488 (1:1000; Abcam cat# ab150169, RRID:AB_2636803), goat anti-chicken Alexa Fluor 405 (1:1000; Abcam cat# ab175674, RRID:AB_2890171), goat anti-mouse Alexa Fluor 488 (1:1000; Abcam cat# ab150113, RRID:AB_2576208), goat anti-mouse Alexa Fluor 594 (1:1000; Abcam cat # ab150120, RRID:AB_2631447), and goat-anti rabbit Atto 647 (1:1000; Rockland cat# 611-156-122, RRID:AB_10893043).

### Measurement of Sec24D-ERES in SNc DA neurons

Midbrain sections were immunostained for TH and Sec24D, which is a protein component of ERES, and imaged on an inverted Olympus FV3000 laser-scanning confocal microscope with a 60x oil immersion objective (NA 1.35). TH and Sec24D-ERES were detected using goat anti-chicken Alexa Fluor 488 and goat anti-rabbit Alexa Fluor 647 secondary antibodies, respectively. LED excitation was applied at 488 nm (TH), 561 nm (mCherry), and 647 nm (Sec24D-ERES). Microscope parameters, including LED power, high voltage, gain, offset, and aperture diameter, were optimized to avoid image saturation and held constant across all imaging sessions.

Individual TH+ SNc DA neuron cell bodies were imaged at 60x magnification with 4.11x digital zoom. For each neuron, an initial optical plane was selected using the TH channel, centered on a focal plane in which the nucleus was clearly identifiable. Five optical sections were acquired on each side of this reference plane for both TH and Sec24D-ERES channels, yielding 10 optical sections per neuron at a step size of 0.49 μm. Cells were randomly selected from approximately three midbrain sections per animal.

Sec24D-ERES structures were quantified per neuron in a blinded manner using ImageJ. For each TH+ SNc DA neuron, a maximum intensity z-projection of the Sec24D-ERES channel was generated and manually thresholded. Regions of interest (ROIs) corresponding to individual ERES structures were then defined from the thresholded images using the Analyze Particles function in ImageJ, with an ROI area constraint of 0.01–1000 μm². These ROIs were used to determine the total number, area, and intensity of Sec24D-ERES per TH+ neuron.

### Quantification of autophagic flux in SNc DA neurons

Assessment of LC3B and p62 expression was utilized to assess autophagic flux changes in SNc DA neurons. Midbrain sections were immunostained for TH, LC3B, and p62, then imaged on an inverted Olympus FV3000 laser-scanning confocal microscope with a 60x oil immersion objective (NA 1.35). TH, p62, and LC3B were detected using goat anti-chicken Alexa Fluor 405, goat anti-mouse Alexa Fluor 488, and goat anti-rabbit Alexa Fluor 647 secondary antibodies, respectively. LED excitation was applied at 405 nm (TH), 488 nm (p62), and 647 nm (LC3B). Microscope parameters, including LED power, high voltage, gain, offset, and aperture diameter, were optimized to avoid image saturation and held constant across all imaging sessions.

Individual TH+ SNc DA neuron cell bodies were imaged at 60x magnification with 4.11x digital zoom. For each neuron, an initial optical plane was selected using the TH channel, centered on a focal plane in which the nucleus was clearly identifiable. Five optical sections were acquired on each side of this reference plane for all channels, yielding 10 optical sections per neuron at a step size of 0.49 μm. Cells were randomly selected from approximately three midbrain sections per animal.

LC3B+ and p62+ structures were quantified per neuron in a blinded manner using ImageJ. For each TH+ SNc DA neuron, maximum intensity z-projections of the LC3B and p62 channels were generated and manually thresholded. Regions of interest (ROIs) corresponding to individual LC3B+ structures or p62+ structures were then defined from the thresholded images using the Analyze Particles function in ImageJ, with an ROI area constraint of 0.01–1000 μm². These ROIs were used to determine the total number of LC3B+ and p62+ structures per TH+ neuron.

### Quantification of LAMP1+ lysosomes in SNc DA neurons

Midbrain sections were immunostained for TH and LAMP1, then imaged on an inverted Olympus FV3000 laser-scanning confocal microscope with a 60x oil immersion objective (NA 1.35). TH and LAMP1 were detected using goat anti-chicken Alexa Fluor 594 and goat anti-rabbit Alexa Fluor 488 secondary antibodies, respectively. LED excitation was applied at 594 nm (TH), and 488 nm (LAMP1). Microscope parameters, including LED power, high voltage, gain, offset, and aperture diameter, were optimized to avoid image saturation and held constant across all imaging sessions.

Individual TH+ SNc DA neuron cell bodies were imaged at 60x magnification with 4.11x digital zoom. For each neuron, an initial optical plane was selected using the TH channel, centered on a focal plane in which the nucleus was clearly identifiable. Five optical sections were acquired on each side of this reference plane for all channels, yielding 10 optical sections per neuron at a step size of 0.49 μm. Cells were randomly selected from approximately three midbrain sections per animal.

LAMP1+ structures were quantified per neuron in a blinded manner using ImageJ. For each TH+ SNc DA neuron, maximum intensity z-projections of the LAMP1 channel were generated and manually thresholded. Regions of interest (ROIs) corresponding to individual LAMP1+ structures were then defined from the thresholded images using the Analyze Particles function in ImageJ, with an ROI area constraint of 0.01–1000 μm². These ROIs were used to determine the total number of LAMP1+ structures per TH+ neuron.

### Quantification of SNc DA neuron loss

SNc DA neurodegeneration following 6-OHDA lesion was assessed using TH immunolabeling as a marker for visualizing SNc DA neurons in mouse midbrain sections. All mouse midbrain sections were assessed for the number of SNc DA neurons as well as TH+ SNc DA neuron intensity and area on the 6-OHDA lesioned and unlesioned sides. The method of assessing multiple parameters of SNc DA neuron structure not only enables cell number quantification, but also captures all functional compartments of SNc DA neurons, including dendritic arbors of SNc DA neurons. For each animal, six midbrain sections spaced 120 µm apart were collected, of which four sections were selected for analysis based on clear visual distinction between the SNc and VTA. Sections were scanned on an Olympus VS120 virtual slide scanning microscope using a 10x air objective, with TH-labeled DA neurons and processes captured at 488 nm excitation and an exposure time of 400 ms per section.

A 20 µm thick optical z-stack was acquired per section using consistent imaging parameters, maintained across all sections and animals. Z-stacks were sum-projected in QuPath, after which Fiji’s polygon tool was used to manually delineate ROIs around the lesioned and unlesioned SNc. Specifically, for each image, 10 mm² rectangular ROIs were drawn to encompass the lesioned and unlesioned SNc. For TH+ cell count, a blind analyzer manually counted the number of TH+ neuronal soma on the lesioned and unlesioned SNc from midbrain sections of each mouse. For TH area and intensity, each ROI was thresholded by a blind analyzer to isolate TH+ cell bodies and fibers in each mouse midbrain section, from which integrated SNc fluorescence intensities per section were extracted. As an additional measure, lesioned-to-unlesioned SNc DA neuron cell count, TH+ area and fluorescence intensity ratios were generated for each experimental group.

### Quantification of DLS TH intensity

For each animal, 4 striatal sections spaced 320 µm apart were collected and scanned on an Olympus VS120 virtual slide scanning microscope using a 10x air objective, with TH-labeled DA processes in the striatum captured at 488 nm excitation and an exposure time of 400 ms per section. For each image, rectangular ROIs (10 mm²) were drawn to encompass the entire striatal section. A 20 µm thick optical z-stack was acquired per section using consistent imaging parameters maintained across all sections and animals. Z-stacks for each section were sum-projected in QuPath, after which Fiji’s polygon tool was used to manually delineate ROIs in the lesioned and unlesioned DLS. Intensities from all striatal sections per mouse were summed separately for the lesioned and unlesioned DLS. Lesioned-to-unlesioned fluorescence intensity ratios were then compared across experimental groups.

### Quantification of astrocyte reactivity

Astrocyte reactivity following 6-OHDA lesion was assessed using glial fibrillary acid protein (GFAP) immunostaining, and measurement of GFAP intensity and area in the SNc. For each animal, three midbrain sections spaced 320 µm apart were collected and all were utilized for analysis. Sections were scanned on an Olympus VS120 virtual slide scanning microscope using a 10x air objective, with GFAP-labeled astrocytes in the SNc captured at 594 nm excitation and an exposure time of 400 ms per section. For each image, rectangular ROIs (10 mm²) were drawn to encompass both the lesioned and unlesioned SNc. A 20 µm optical z-stack was acquired per section under consistent imaging parameters maintained across all sections and animals. Z-stacks were sum-projected in QuPath, after which Fiji’s polygon tool was used to manually delineate ROIs around the lesioned and unlesioned SNc. Each ROI was thresholded to isolate GFAP+ astrocytes, from which mean intensity and area were extracted. Intensity and area measurements from the three midbrain sections were averaged per mouse for the lesioned and unlesioned SNc, and both values were compared across experimental groups.

### Quantification of microglial reactivity

Microglial reactivity following 6-OHDA lesion was assessed using immunolabeled ionized calcium binding adaptor molecule 1 (IBA1) intensity and area in the SNc. For each animal, three midbrain sections spaced 320 µm apart were collected and all were utilized for analysis. Sections were scanned on an Olympus VS120 virtual slide scanning microscope using a 10x air objective, with IBA1-labeled astrocytes in the SNc captured at 594 nm excitation and an exposure time of 400 ms per section. For each image, rectangular ROIs (10 mm²) were drawn to encompass both the lesioned and unlesioned SNc. A 20 µm optical z-stack was acquired per section under consistent imaging parameters maintained across all sections and animals. Z-stacks were sum-projected in QuPath, after which Fiji’s polygon tool was used to manually delineate ROIs around the lesioned and unlesioned SNc. Each ROI was thresholded to isolate IBA1+ microglia, from which mean intensity and area were extracted. Intensity and area measurements from the three midbrain sections were averaged per mouse for the lesioned and unlesioned SNc, and both values were compared across experimental groups.

### Statistical analyses

All statistical analyses were conducted in RStudio and OriginLab. For the apomorphine rotation behavioral assay, the effects of genotype on rotational behavior were evaluated using a two-way repeated measures ANOVA, with genotype and testing day as the two factors; testing day served as the repeated measure and genotype as the between-subject factor. A p-value below 0.05 was considered statistically significant. For all datasets represented as bar graphs, normally distributed data were analyzed with a two-sample t-test, while a Mann-Whitney test was applied to non-normally distributed data; in both cases, p < 0.05 was the threshold for statistical significance.

All datasets represented as violin plots adjacent to bar graphs were tested for statistical significance using a linear mixed-effects model (LMM) that takes into account cell level as well as mouse level sampling. All LMM analyses utilized R (R Foundation for Statistical Computing) along with the lme4, lmerTest, glmmTMB, DHARMa, car, and emmeans packages. Outcome variables were first classified as continuous or discrete count data. Continuous data were analyzed using either Gaussian linear mixed-effects models (LMMs) or Gamma generalized linear mixed-effects models (GLMMs), whereas discrete data were analyzed using either Poisson or negative binomial GLMMs. Model selection was guided by inspection of the dataset distribution, residual diagnostics, and Akaike information criterion (AIC). For continuous data, Gaussian models were preferred when data approximated normality and exhibited homoscedasticity, whereas Gamma models were selected for strictly positive, right-skewed data with improved diagnostic performance. For discrete data, Poisson models were used when dispersion assumptions were met, whereas negative binomial models were selected for overdispersed data. All models included treatment as a fixed effect and mouse as a random intercept to account for repeated measurements within animals. Model assumptions were evaluated using graphical residual diagnostics, including Q–Q plots, residual-versus-fitted plots for Gaussian models, and simulation-based residual diagnostics using the DHARMa package for all models.

Following model selection, statistical significance of fixed effects was assessed using Type III analysis of variance (ANOVA). Estimated marginal means (EMMs) and their standard errors were calculated using the emmeans package, and pairwise comparisons between treatment groups were performed on the model-estimated marginal means. All sample sizes and the specific statistical tests used for each experiment are reported in the corresponding figure legends.

## Results

### The brain-selective estrogen, DHED remodels Sec24D-ERES in SNc DA neurons of male β2-upregulated transgenic mice

We previously demonstrated that constitutive upregulation of β2 subunit-containing nAChRs (β2* nAChRs) can be genetically encoded via two mutations (344-LFM-346 and 365-AAQA-368) in the M3-M4 loop of the β2 nAChR subunit (Srinivasan et al. 2011). To this end, we previously created a transgenic mouse line carrying both mutations in the M3-M4 loop of β2 nAChR subunits, which we refer to as β2-upregulated mice (Figure 1A) (Pandey et al. 2026). Importantly, in these transgenic mice, we observed that constitutive upregulation of β2* nAChRs results in Sec24D-ERES upregulation and neuroprotection only in female, but not male, parkinsonian mice. Given these findings, along with our previous studies demonstrating that the estrogen, 17β-estradiol is required for the neuroprotective effect of pharmacologic β2* nAChR upregulation via cytisine-mediated chaperoning (Zarate et al. 2025), we hypothesized that 17β-estradiol is critical for mediating neuroprotection in 6-OHDA exposed female transgenic β2-upregulated mice (Figure 1A).

**Figure 1.**
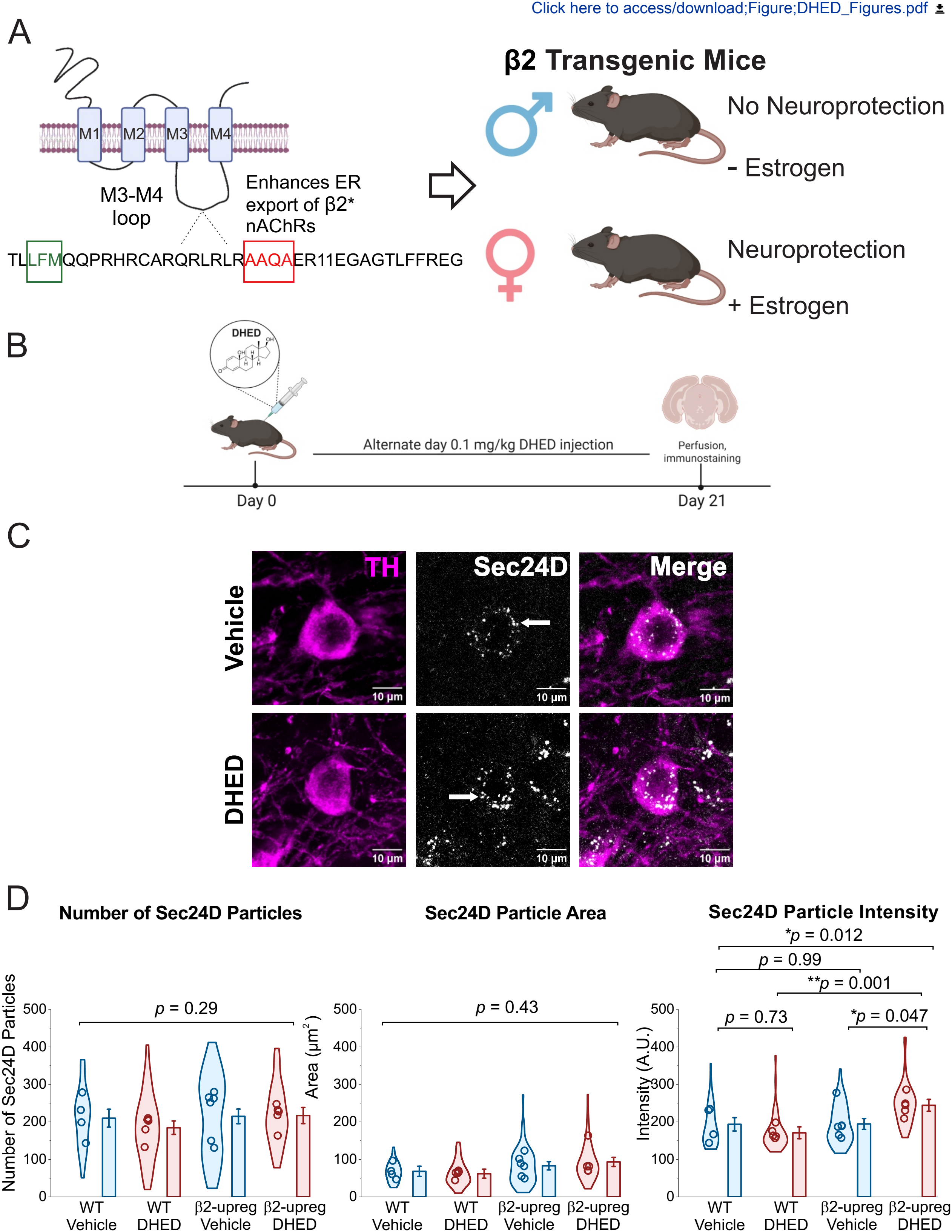
DHED administration induces Sec24D-ERES remodeling in DA neurons of β2-upregulated male mice. **(A)** Schematic depicting the addition of an ER-exit motif (green) and disruption of ER-retention motif (red) in the M3 loop of the β2 nAChR subunit in β2-upregulated mice. Previously, it was found that while female β2-upregulated mice demonstrated neuroprotection, male β2-upregulated mice did not. **(B)** Schematic representation of DHED administration across the time course of the 21-day experiment. Mice were administered 0.1 mg/kg DHED on alternate days throughout the entirety of the experimental timeline, and on day 21, mice were perfused. Brains were collected, sectioned, and immunostained. **(C)** Representative confocal images of SNc DA neurons from male β2-upregulated mice injected with vehicle (top) or DHED (bottom) stained for TH (magenta) and Sec24D (white). White arrows indicate Sec24D-ERES particles. Scale bar = 10 μm. **(D)** Violin plots and bar graphs depicting number of Sec24D-ERES particles (left), Sec24D particle area per DA neuron (middle), and Sec24D-ERES particle intensity (right). For violin plots, distribution height represents range of individual neuron values per group and circles represent averages per mouse. Bars within violin plots represent estimated marginal means after linear mixed model analysis. n = 4 Wild Type Vehicle, n = 5 Wild Type DHED, n = 6 β2-upregulated Vehicle, n = 5 β2-upregulated DHED. p-value for Sec24D-ERES number is based on Type III ANOVA after Poisson generalized linear mixed model, and p-values for area and intensity are based on Type III ANOVA with pairwise Tukey’s test after Gaussian linear mixed models and error bars represent ± S.E.M. WT indicates Wild Type, β2-upreg indicates β2-upregulated mice.

Based on our studies demonstrating that nAChR-mediated Sec24D-ERES upregulation is required for neuroprotection in female mice (Zarate et al. 2021; Pandey et al. 2026), we first assessed the extent to which Sec24D-ERES upregulation occurs in male β2-transgenic mice exogenously supplemented with brain-specific 17β-estradiol, derived from the prodrug, DHED (Figure 1B). In contrast to our previous studies demonstrating an increase in number of Sec24D-ERES in DA neurons of female cytisine-treated and female β2-upregulated mice, we found that male DHED-treated β2-transgenic mice did not exhibit a change in number of Sec24D-ERES (Number of Sec24D-ERES per cell: WT Vehicle, 209.94 ± 23.97; WT DHED, 184.62 ± 17.92; β2-transgenic Vehicle, 214.82 ± 19.39; β2-transgenic DHED, 217.12 ± 21.44, p = 0.29) or area of Sec24D-ERES (Sec24D-ERES area per cell: WT Vehicle, 68.24 ± 13.68; WT DHED, 61.97 ± 12.02; β2-transgenic Vehicle, 83.09 ± 11.06; β2-transgenic DHED, 93.44 ± 12.10, p = 0.43) in DA neurons (Figure 1C and D). However, we observed a significant ∼20% increase in Sec24D mean intensity within SNc DA neuron of DHED-treated β2-upregulated males when compared to both WT littermates and vehicle treated β2-upregulated male mice (Mean Sec24D intensity per particle: WT Vehicle, 193.66 ± 17.84; WT DHED, 171.12 ± 15.73; β2-transgenic Vehicle, 194.60 ± 14.44; β2-transgenic DHED, 244.41 ± 15.81, *p* = 0.012) (Figure 1C and D). Taken together, these results suggest that DHED increases Sec24D protein localization within the ERES of SNc DA neurons from male β2-upregulated transgenic mice, which suggests that DHED induces a remodeling of ERES structure in these mice.

### DHED reduces 6-OHDA-induced contralateral rotations in male β2-upregulated mice

We next sought to assess if ERES remodeling induced by the brain-selective estrogen, DHED confers neuroprotection in SNc DA neurons of male β2-upregulated mice. To do this, we measured the effect of DHED on apomorphine rotations following exposure of β2-upregulated mice to 6-OHDA. Following baseline measurement of apomorphine-induced contralateral rotational behavior on day -7, mice were unilaterally injected with 6-OHDA into the DLS (day 0), then assessed for apomorphine-induced contralateral rotations on days 14, 21 and 28, and perfused for brain extraction and immunostaining of brain sections after apomorphine rotations on day 28 (Figure 2A).

**Figure 2.**
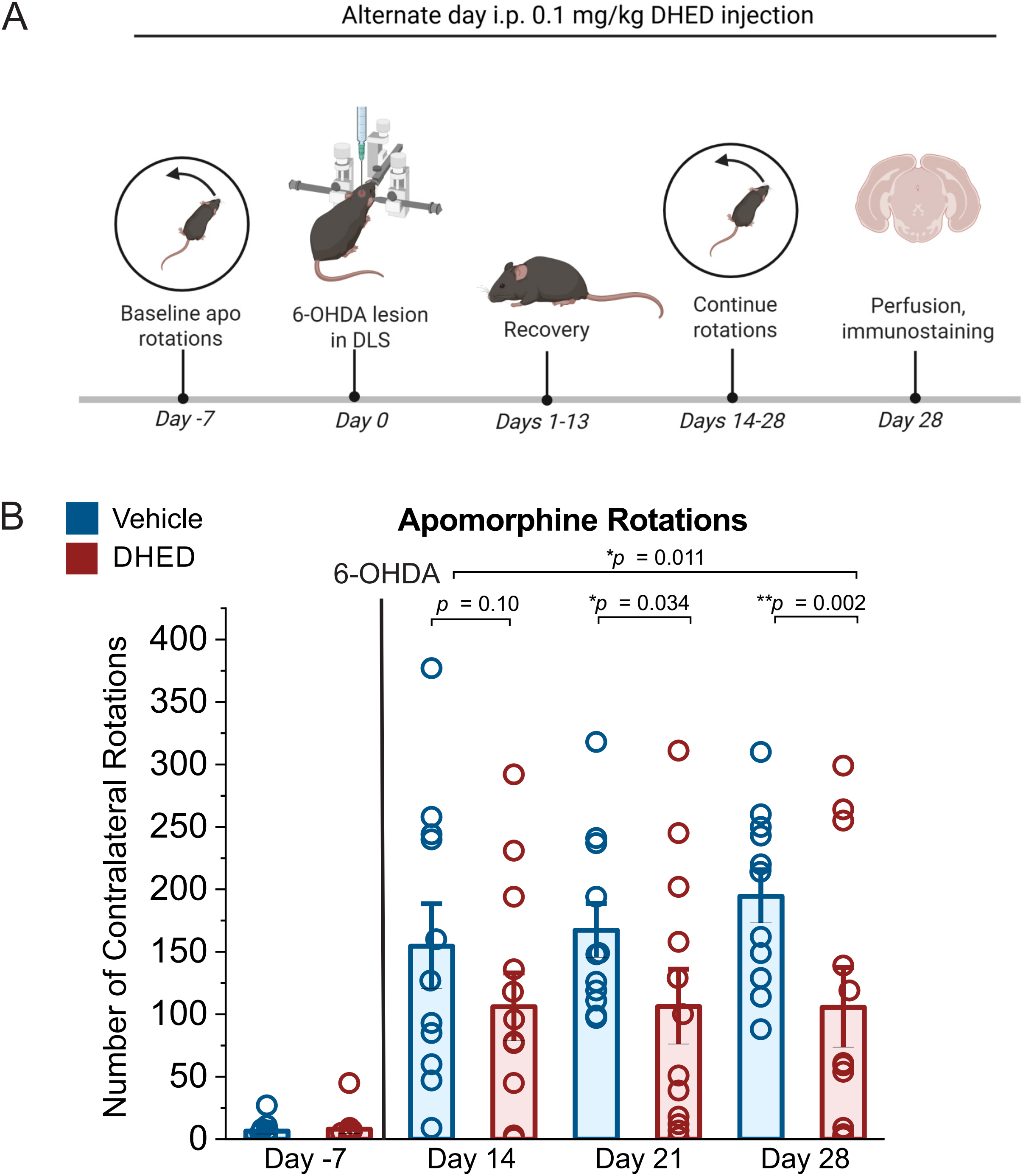
DHED reduces contralateral apomorphine-induced rotations in β2-upregulated male mice. **(A)** Schematic depicting the experimental timeline for the 6-OHDA PD model using male β2-upregulated mice. After conducting baseline apomorphine rotations, mice were administered a unilateral 6-OHDA lesion in the DLS on experimental day 0, and rotation assays were completed again on days 14, 21, and 28. Mice were then perfused on Day 28, and tissue was immunostained for experiments described in the remaining figures. **(B)** Bar graph showing apomorphine-induced rotations on days -7, 14, 21, and 28, in mice with unilateral striatal 6-OHDA lesion performed on day 0. Circles represent individual mice, bars represent mean. Vehicle n = 11, DHED n = 12. p-values are based on a two-way repeated measures ANOVA (treatment*time) for comparisons in number of apomorphine-induced rotations at 14, 21, and 28 days after 6-OHDA lesions, with post-hoc Tukey’s test. All error bars represent ± S.E.M.

We found that when compared to vehicle-treated male β2-upregulated mice, DHED-treated male β2-upregulated mice exhibited a significant, 40 to 50% decrease in apomorphine-induced contralateral rotations on all days tested post-6-OHDA (number of contralateral rotations/15 min, Vehicle β2-upregulated mice Day -7, 6.45 ± 2.27; DHED β2-upregulated mice Day -7, 8.08 ± 3.43; Vehicle β2-upregulated mice Day 7, 154 ± 33.92; DHED β2-upregulated mice Day 7, 106 ± 27.12; Vehicle β2-upregulated mice Day 14, 167.18 ± 21.58; DHED β2-upregulated mice Day 14, 106.17 ± 29.97; Vehicle β2-upregulated mice Day 21, 194.45 ± 21.18; DHED β2-upregulated mice Day 21, 105.58 ± 31.87; *p = 0.011, based on two-way repeated-measures ANOVA with post hoc Tukey’s test for comparison between treatment groups) (Figure 2B). These data suggest that DHED attenuates 6-OHDA-induced motor deficits in β2-upregulated male mice.

### DHED reduces 6-OHDA-induced SNc DA neuron loss in male β2-upregulated mice

Having found a significant reduction in apomorphine-induced contralateral rotations in DHED treated β2-upregulated male mice, we next quantified SNc DA neuron loss in midbrain sections from these mice following immunostaining for TH (Figure 3A). We found that when compared to vehicle treated littermates, DHED treated β2-upregulated male transgenic mice showed a significant 3-fold greater number of TH+ neurons in the lesioned SNc (Figure 3B), as well as significantly greater TH area (Figure 3C), and TH intensity (Figure 3D) (SNc DA neuron number: Vehicle β2-upregulated mice unlesioned, 378.73 ± 30.35; Vehicle β2-upregulated mice lesioned, 63.91 ± 16.63; *p* < 0.0001; DHED β2-upregulated mice unlesioned, 347.67 ± 19.17; DHED β2-upregulated mice lesioned, 164.75 ± 23.26; *p* < 0.0001; *p* = 0.002 two-sample t-test between lesioned vehicle and lesioned DHED. TH Area: Vehicle β2-upregulated mice unlesioned, 221358.62 ± 25691.01; Vehicle β2-upregulated mice lesioned, 29281.08 ± 7863.90; *p* < 0.0001; DHED β2-upregulated mice unlesioned, 228800.90 ± 28412.46; DHED β2-upregulated mice lesioned, 124854.33 ± 28070.39; *p* = 0.016; *p* = 0.006 two sample t-test between lesioned vehicle and lesioned DHED. TH Integrated density: Vehicle β2-upregulated mice unlesioned, 1.71 x 10^-9^ ± 3.96 x 10^-8^; Vehicle β2-upregulated mice lesioned, 1.55 x 10^-8^ ± 6.66 x 10^-7^; *p* = 0.002; DHED β2-upregulated mice unlesioned, 2.37 x 10^-9^ ± 4.12 x 10^-8^; DHED β2-upregulated mice lesioned, 1.16 x 10^-9^ ± 3.24 x 10^-8^; *p* = 0.031; *p* = 0.01 two-sample t-test between lesioned vehicle and lesioned DHED).

**Figure 3.**
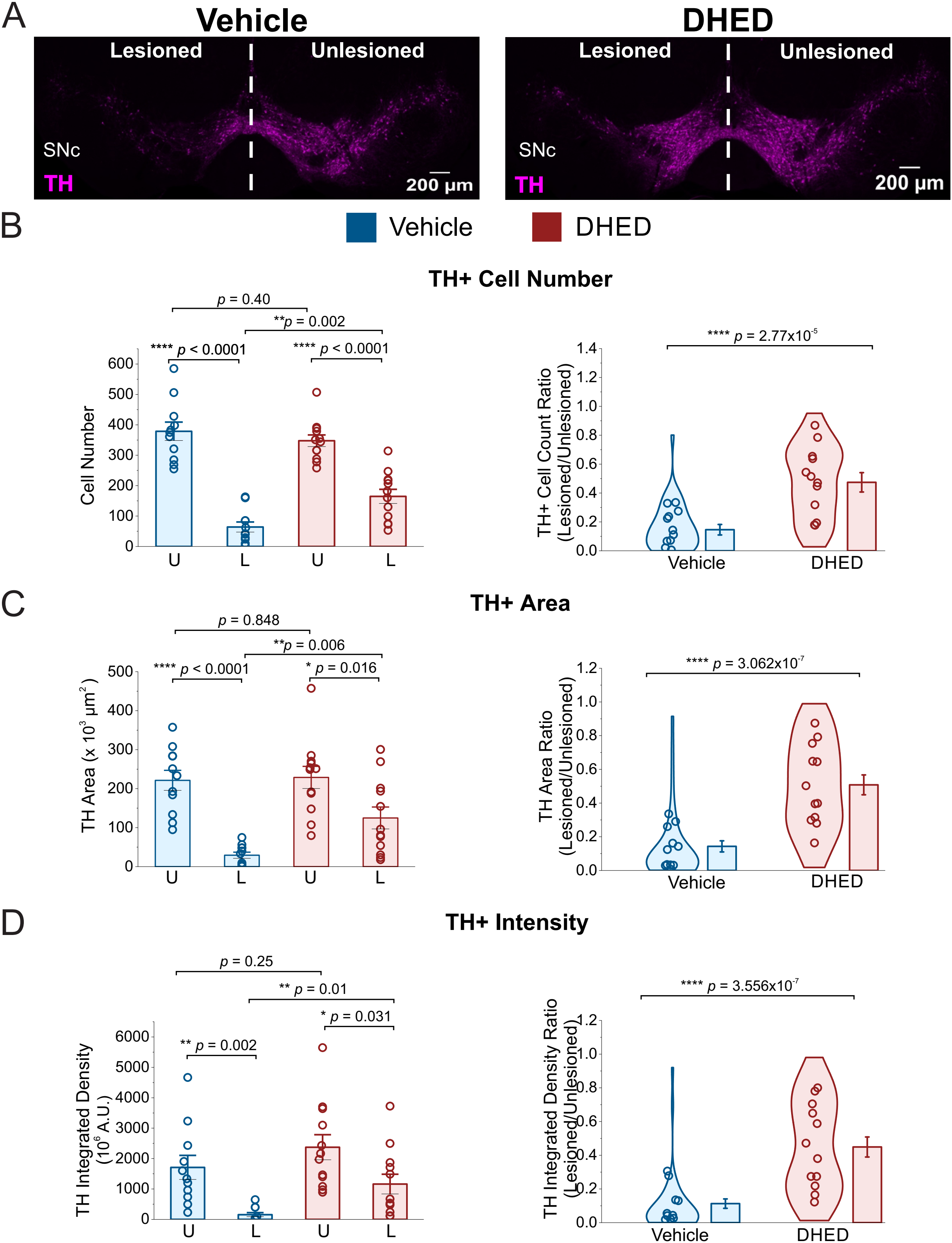
DHED protects against SNc DA neuron loss in β2-upregulated male mice after 6-OHDA lesion. **(A)** Representative images of midbrain sections from vehicle-treated (left) and DHED-treated (right) β2-upregulated male mice, immunostained for TH (magenta). Scale bar = 200 μm. **(B)** Bar graphs comparing SNc DA neuron number within the lesioned and unlesioned SNc (left), and violin plots comparing the DA neuron number lesioned/unlesioned ratio (right). **(C)** Bar graphs comparing SNc TH area within the lesioned and unlesioned SNc (left), and violin plots comparing the TH area lesioned/unlesioned ratio (right). **(D)** Bar graphs comparing SNc TH intensity within the lesioned and unlesioned SNc (left), and violin plots comparing the TH intensity lesioned/unlesioned ratio (right). For all graphs, vehicle n = 11, DHED n = 12. For all bar graphs, circles represent individual mice and bars represent group means. p-values are based on two-sample t-tests and error bars represent ± S.E.M. For all violin plots, distribution height represents range of individual neuron data points per group, circles represent averages per mouse. Bars within violin plots represent estimated marginal means after linear mixed model analysis. p-values are based on Type III ANOVA after Gaussian linear mixed model. Error bars represent ± S.E.M.

To control for variations in TH immunostaining and SNc DA neuron content across sections throughout the midbrain of mice, we also derived ratios of 6-OHDA lesioned to unlesioned SNc for TH+ DA neuron count, TH area and TH intensity in the SNc from all mice. We found that when compared to vehicle-treated β2-upregulated male mice, DHED-treated β2-upregulated male mice demonstrated a significant 3-fold increase in ratios across all three ratio parameters (DA neuron count: Vehicle β2-upregulated, 0.146 ± 0.036; DHED β2-upregulated, 0.474 ± 0.067; *p* = 2.77 x 10^-5^; TH area: Vehicle β2-upregulated, 0.143 ± 0.033; DHED β2-upregulated, 0.508 ± 0.059; *p* = 3.06 x 10^-7^; TH intensity: Vehicle β2-upregulated, 0.113 ± 0.028; DHED β2-upregulated, 0.449 ± 0.059; *p* = 3.56 x 10^-7^) (Figures 3B-D).

### DHED reduces 6-OHDA-induced loss of TH+ SNc axons in the DLS of male β2-upregulated mice

Having found a neuroprotective effect of DHED on SNc DA neurons in 6-OHDA lesioned male β2-upregulated mice, we sought to assess the extent to which axonal terminals from SNc DA neurons in these mice are preserved. To do this, we performed TH immunostaining of striatal sections from all 6-OHDA lesioned β2-upregulated male mice treated with either DHED or vehicle 6-OHDA, and measured TH intensity in SNc DA axonal terminals within the DLS (Figure 4A). We found that when compared to the vehicle β2-upregulated male mice, the DLS of DHED-treated β2-upregulated male mice showed a significant ∼30% increase in TH intensity in the lesioned DLS, as well as ∼30% greater lesioned to unlesioned DLS TH intensity ratio (TH Intensity: Vehicle β2-upregulated mice unlesioned, 4199.51 ± 221.19; Vehicle β2-upregulated mice lesioned, 2737.16 ± 208.12; *p* = 1.06 x 10^-4^; DHED β2-upregulated mice unlesioned, 4155.75 ± 184.17; DHED β2-upregulated mice lesioned, 3358.85 ± 156.31; *p* = 0.003; *p =* 0.03 two-sample t-test between lesioned vehicle and lesioned DHED; TH intensity ratios: Vehicle β2-upregulated, 0.655 ± 0.037; DHED β2-upregulated, 0.821 ± 0.035; *p* = 0.001) (Figure 4B).

**Figure 4.**
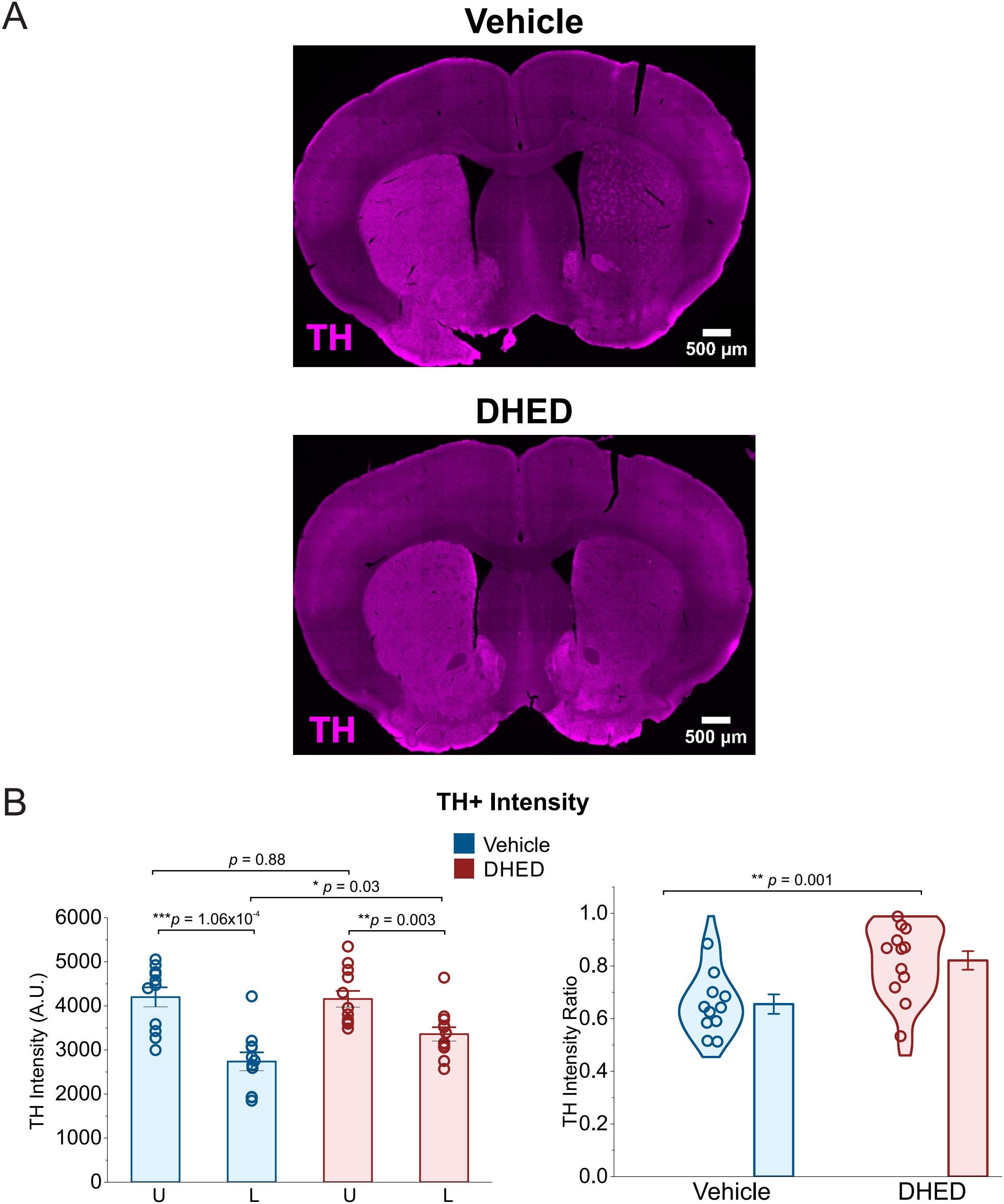
DHED protects against loss of DA neuron axon terminals in the DLS of β2-upregulated male mice after 6-OHDA lesion. **(A)** Representative images of striatal sections from vehicle treated (top) and DHED-treated (bottom) β2-upregulated male mice, immunostained for TH (magenta). Scale bar = 500 μm. **(B)** Bar graphs comparing DLS TH intensity within the lesioned and unlesioned DLS (left), and violin plots comparing the DLS TH intensity lesioned/unlesioned ratio (right). For all graphs, vehicle n = 11, DHED n = 12. For the bar graph, circles represent mice and bars represent group means. p-values are based on two-sample t-tests and error bars represent ± S.E.M. For all violin plots, distribution height represents range of individual neuron data points per group, circles represent averages per mouse. Bars within violin plots represent estimated marginal means after linear mixed model analysis. Violin plot p-values are based on Type III ANOVA with pairwise Tukey’s test after Gaussian linear mixed model. Error bars represent ± S.E.M.

### DHED reduces 6-OHDA-induced astrocyte reactivity in the SNc of male β2-transgenic mice

Our data thus far demonstrate that exogenous brain-selective estrogen supplementation with DHED remodels Sec24D-ERES in SNc DA neurons of male β2-upregulated mice, and this is accompanied by reduced parkinsonian motor deficits as well as a significant reduction in SNc DA neuron and DLS axonal loss in the 6-OHDA lesioned side of these mice. Based on these data, we next sought to determine whether DHED-mediated neuroprotection in 6-OHDA male β2-transgenic mice attenuates astrocyte reactivity in the SNc. To accomplish this, we imaged midbrain sections co-immunostained with GFAP and TH from 6-OHDA-lesioned vehicle or DHED-treated β2-upregulated male mice (Figure 5A) and measured the intensity and area of GFAP in the SNc (Figure 5B).

**Figure 5.**
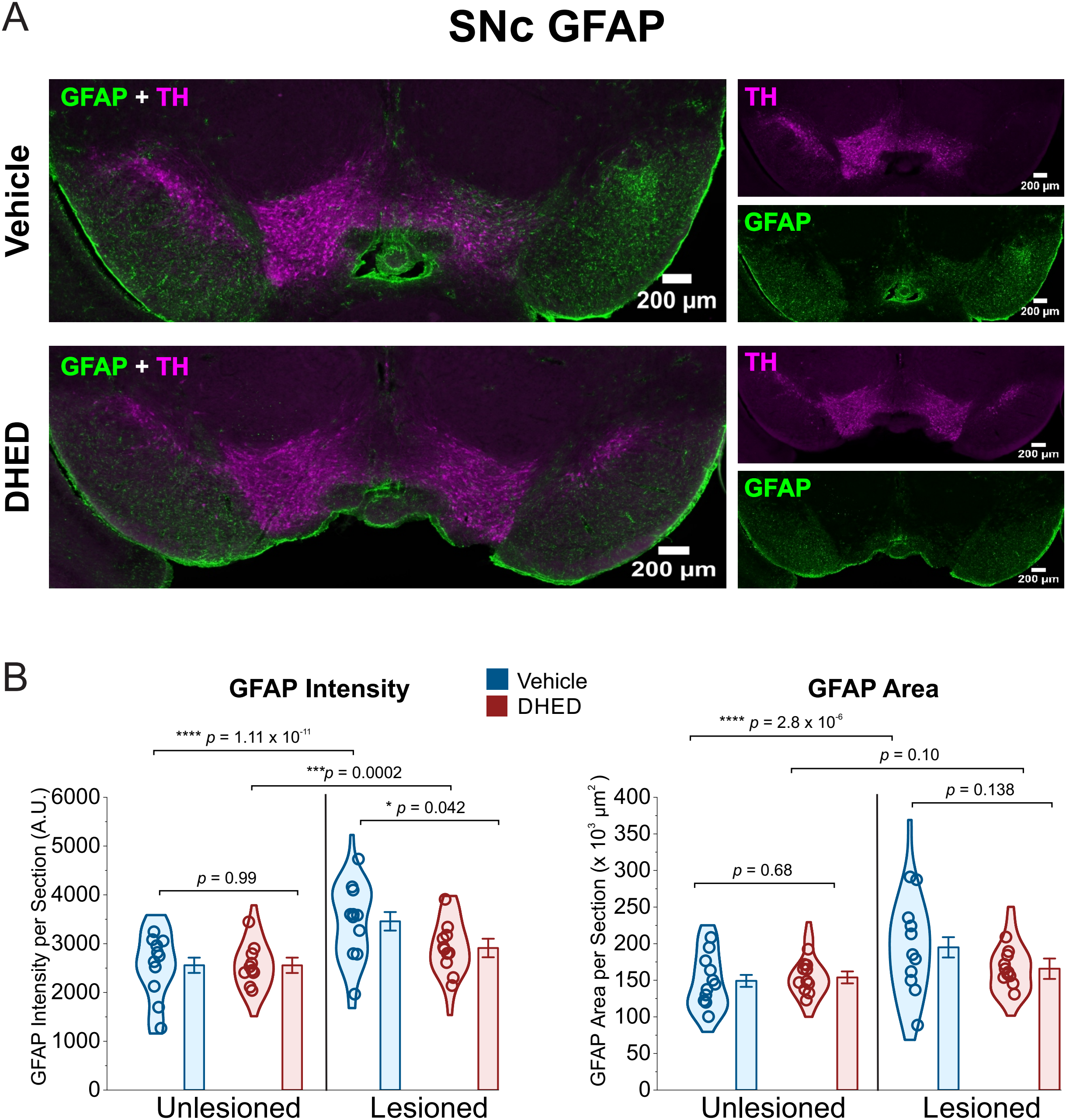
DHED reduces 6-OHDA-induced astrocyte reactivity in the lesioned SNc of β2-upregulated male mice. **(A)** Representative images of midbrain sections from vehicle-treated (top) and DHED-treated (bottom) β2-upregulated male mice after 6-OHDA lesion, with TH (magenta) and GFAP (green) immunostaining. Scale bar = 200 μm. **(B)** Violin plots comparing the GFAP intensity (left) and GFAP area (right) between lesioned and unlesioned SNc. For all graphs, vehicle n = 11, DHED n = 12. For all violin plots, distribution height represents range of individual midbrain section values per group, and circles represent averages per mouse. Bars within violin plots represent estimated marginal means after linear mixed model analysis. Violin plot p-values are based on Type III ANOVA with pairwise Tukey’s test after Gaussian linear mixed model. Error bars represent ± S.E.M.

When compared to vehicle-treated male β2-transgenic mice, DHED-treated male mice exhibited significantly decreased SNc GFAP intensity on the 6-OHDA-lesioned side of the brain (GFAP intensity: Vehicle β2-upregulated mice unlesioned, 2557 ± 157; DHED β2-upregulated mice unlesioned, 2556 ± 157; *p* =0.99; Vehicle β2-upregulated mice lesioned, 3458 ± 190; DHED β2-upregulated mice lesioned, 2911 ± 190; *p* = 0.042). Additionally, we found that while 6-OHDA induced a significant increase in SNc GFAP area in the lesioned brain compared to the unlesioned brain of vehicle-treated mice, DHED treatment ameliorated this increase between the lesioned and unlesioned SNc (GFAP area: Vehicle β2-upregulated mice unlesioned, 149153 ± 8160; Vehicle β2-upregulated mice lesioned, 194976 ± 13900; *p =* 2.8 x 10^-6^; DHED β2-upregulated mice unlesioned, 153911 ± 8160; DHED β2-upregulated mice lesioned, 165782 ± 13900; *p* = 0.10) (Figure 5A and B). Together, these data suggest that in addition to preserving SNc DA neuron loss, DHED reduces SNc astrocyte reactivity after 6-OHDA lesion.

### DHED does not reduce 6-OHDA-induced microglial reactivity in the SNc of male β2-transgenic mice

To assess for changes in microglial reactivity, we co-immunostained midbrain sections of all 6-OHDA-lesioned mice with TH and IBA1 (Figure 6A), and measured IBA1 intensity and area in the SNc (Figure 6B). We found that in vehicle-treated male β2-transgenic mice, SNc IBA1 was significantly increased in the lesioned SNc when compared to the unlesioned side. By contrast, DHED-treated male β2-upregulated mice demonstrate no change in IBA1 intensity between the lesioned and unlesioned side (IBA1 intensity: Vehicle β2-upregulated mice unlesioned, 11370 ± 394; Vehicle β2-upregulated mice lesioned, 13283 ± 450; *p* = 1.59 x 10^-5^; DHED β2-upregulated mice unlesioned, 12180 ± 394; DHED β2-upregulated mice lesioned, 12638 ± 450; *p* = 0.07). Additionally, SNc IBA1 showed no differences in IBA1 area between the lesioned and unlesioned brain in either vehicle or DHED-treated male β2-transgenic mice (IBA1 area: Vehicle β2-upregulated mice unlesioned, 414546 ± 23500; Vehicle β2-upregulated mice lesioned, 438493 ± 34400; *p* = 0.402; DHED β2-upregulated mice unlesioned 405089 ± 23500; DHED β2-upregulated mice lesioned, 408496 ± 34400; *p* = 0.796). These results suggest that DHED treatment exerted minimal effects on SNc microglial reactivity in β2-upregulated male mice.

**Figure 6.**
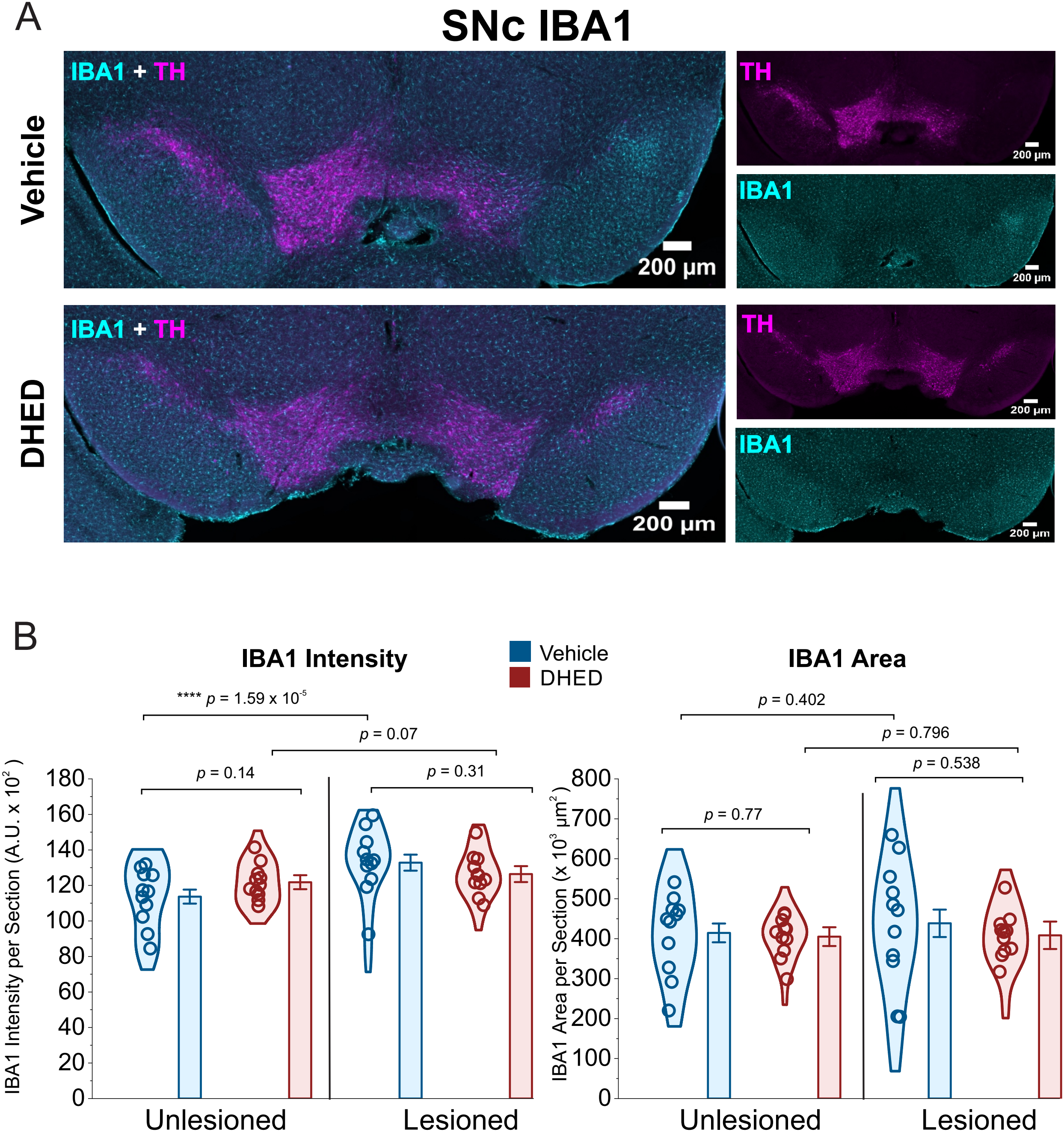
DHED does not reduce 6-OHDA-induced microglial activation in the lesioned SNc of β2-upregulated male mice. **(A)** Representative images of midbrain sections from vehicle-treated (top) and DHED-treated (bottom) β2-upregulated male mice after 6-OHDA lesion, with TH (magenta) and IBA1 (cyan) immunostaining. Scale bar = 200 μm. **(B)** Violin plots comparing the IBA1 intensity (left) and IBA1 area (right) between lesioned and unlesioned SNc. For all graphs, vehicle n = 11, DHED n = 12. For all violin plots, distribution height represents range of individual midbrain section values per group, and circles represent averages per mouse. Bars within violin plots represent estimated marginal means after linear mixed model analysis. Violin plot p-values are based on Type III ANOVA with pairwise Tukey’s test after Gaussian linear mixed model. Error bars represent ± S.E.M.

### DHED enhances autophagic flux in SNc DA neurons of male β2-upregulated mice

Given the importance of the ER in the initiation and maintenance of autophagy, as well as prior literature demonstrating that components of ERES membranes are involved in autophagosome formation (Graef et al. 2013; Ge et al. 2017), we rationalized that DHED-mediated Sec24D-ERES upregulation in SNc DA neurons of male β2-upregulated mice could enhance autophagic flux and protein clearance in SNc DA neurons. To test this, we measured SNc DA neuron expression of LC3B and p62, both of which are markers of autophagic flux (Pankiv et al. 2007) (Figure 7A). When compared to vehicle treated mice, DHED treated β2-upregulated male mice showed a significant ∼40% increase in the number of LC3B+ puncta in SNc DA neurons (LC3B particle count: Vehicle β2-upregulated, 120.06 ± 6.54; DHED β2-upregulated, 179.23 ± 5.21; *p* < 0.0001). In addition, when compared to vehicle treated mice, DHED treated β2-upregulated male mice showed a significant ∼30% reduction in p62+ puncta within SNc DA neurons (p62 particle count: Vehicle β2-upregulated, 67.58 ± 3.33; DHED β2-upregulated, 55.58 ± 2.23; *p* = 0.003; Figure 7B). We also observed a significant 2-fold increase in LC3B/p62 puncta ratio in the DHED-treated group compared to the vehicle group (LC3B/p62 ratio: Vehicle β2-upregulated, 2.21 ± 0.40; DHED β2-upregulated, 3.87 ± 0.67; *p* = 0.025; Figure 7B). Together, these data suggest that DHED enhances autophagic flux in male β2-upregulated mice.

**Figure 7.**
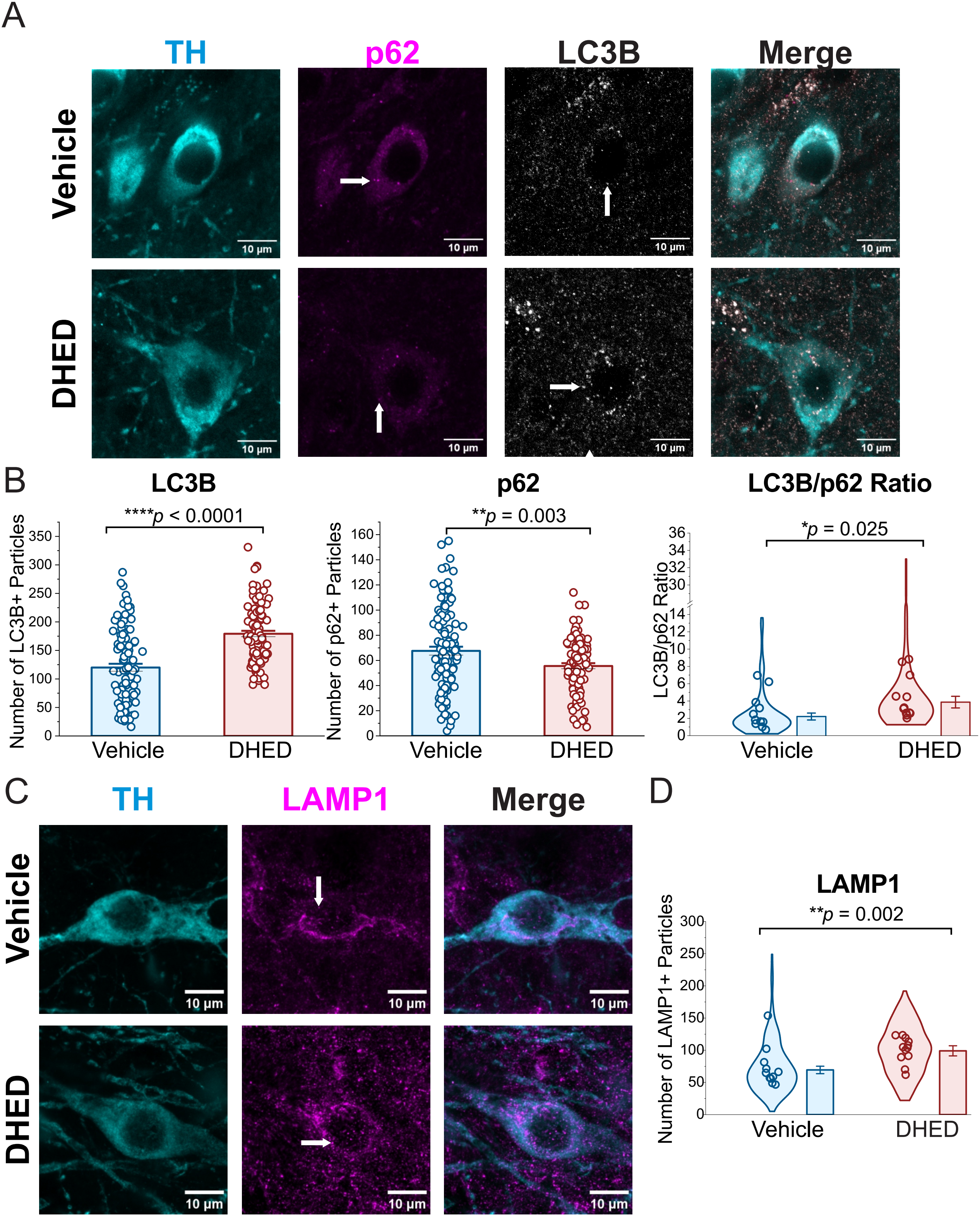
DHED augments autophagic flux and lysosomal activity in DA neurons of β2-upregulated male mice. **(A)** Representative confocal images of SNc DA neurons from vehicle-treated (top) and DHED-treated (bottom) β2-upregulated male mice after 6-OHDA lesion, with TH (cyan), p62 (magenta), and LC3B (white) immunostaining. White arrows indicate LC3B+ and p62+ puncta. Scale bar = 10 μm. **(B)** Left: Bar graph depicting number of LC3B+ particles in individual neurons (vehicle n = 105 neurons, DHED n = 98 neurons); Middle: Bar graph depicting number of p62+ particles in individual neurons (vehicle n = 105 neurons, DHED n = 98 neurons); Right: Violin plot depicting LC3B/p62 ratio in each group (vehicle n = 11 mice, DHED n = 12 mice). **(C)** Representative confocal images of SNc DA neurons from vehicle-treated (top) and DHED-treated (bottom) β2-upregulated male mice after 6-OHDA lesion, with TH (cyan), and LAMP1 (magenta) immunostaining. White arrows indicate LAMP1+ puncta. Scale bar = 10 μm. **(D)** Violin plot depicting LAMP1+ particle count in vehicle and DHED groups. For all bar graphs, circles represent individual neurons and bars represent group means. p-values are based on two-sample t-tests and error bars represent ± S.E.M. For all violin plots, distribution height represents range of individual neuron data points per group, circles represent averages per mouse. Bars within violin plots represent estimated marginal means after linear mixed model analysis. Violin plot p-value for B based on Type III ANOVA after Gaussian linear mixed model. Violin plot p-value for C based on Poisson generalized linear mixed model. Error bars represent ± S.E.M.

### DHED increases lysosomes in SNc DA neurons of male β2-upregulated mice

Given the important role of autophagy in lysosomal biogenesis (Lőrincz and Juhász 2020),we next asked if DHED-induced enhancement of autophagic flux alters the number of lysosomes in SNc DA neurons of male β2-upregulated mice. Confocal imaging of TH+ SNc DA neurons co-labeled with LAMP1 revealed punctate LAMP1+ structures in the cytosol of SNc DA neurons, indicative of lysosomes (Figure 7C). When compared to vehicle-treated β2-upregulated male mice DHED-treated β2-upregulated male mice showed a significant ∼25% increase in LAMP1+ lysosomes in SNc DA neurons (LAMP1 particle count: Vehicle β2-upregulated, 74.11 ± 3.15; DHED β2-upregulated, 100.38 ± 2.85; *p* = 0.002; Figure 7D). Together, these data suggest that one mechanism by which DHED-induced ERES upregulation in SNc DA neurons of male β2-upregulated mice may involve enhanced autophagic flux as well as an increase in lysosomes, which would enhance the proteolytic machinery in these neurons.

## Discussion

We previously demonstrated that β2* nAChR upregulation, achieved either through cytisine-mediated pharmacologic chaperoning or genetic manipulation, is neuroprotective in female but not male mice (Zarate et al. 2021; Pandey et al. 2026). We further showed that depletion of circulating 17β-estradiol abolishes this protection, suggesting that estrogen is required for β2* nAChR-mediated neuroprotection (Zarate et al. 2025). Here, we demonstrate that increasing brain estrogen in male β2-upregulated mice using the brain selective estrogen precursor DHED recapitulates this neuroprotective phenotype. The preclinical finding reported here has important implications for developing novel combined formulations of cytisine along with brain-selective non-feminizing estrogen analogs as an effective neuroprotective strategy against PD in both men and post-menopausal women.

Collectively, our findings identify two, interrelated effects of DHED treatment which drive neuroprotection: Sec24D-ERES remodeling and enhancement of autophagic flux. The first major finding of this study is that DHED remodels Sec24D-positive ERES in male β2-upregulated mice. Unlike female mice, which exhibit an increase in DA neuron ERES number following β2* nAChR upregulation, male mice treated with DHED demonstrate increased Sec24D intensity without an increase in ERES number (Figure 1C and 1D). However, while a difference in the combined effect of elevated brain-derived estrogen and β2* nAChR upregulation on Sec24D-ERES exists between male and female transgenic mice, these divergent changes are both associated with neuroprotection in the 6-OHDA model. Our interpretation of this finding is that in the presence of DHED, the cargo binding protein, Sec24D likely recruits a greater number of β2* nAChRs per ERES site in SNc DA neurons, which is equivalent to increased β2* nAChR chaperoning and upregulation. In multiple prior studies, we have reported that upregulation of β2* nAChRs in combination with estrogen is associated with a reduction in ER stress (Zarate et al. 2021; Pandey et al. 2026). Importantly, each of these studies observed an increase in Sec24D-ERES number in DA neurons of female mice. Although this study is the first to report an increase in Sec24D intensity in the ERES of DA neurons from male mice, studies by others have shown that various forms of ERES remodeling are associated with an enhanced capability to manage the cellular and ER protein burden. For example, Farhan et al. demonstrated that differences in the duration of increased protein cargo load within the ER resulted in divergent structural changes in ERES (Farhan et al. 2008). Specifically, while acute increases in cargo load induced fusion of existing ERES, chronically increased cargo load resulted in the formation of more ERES. Furthermore, Raote et al. found that ERES structure is dynamic, and can adapt in size and morphology that is commensurate with protein cargo of various sizes (Raote et al. 2018). Therefore, we hypothesize that our observation of an increase in Sec24D intensity in DA neurons of DHED-treated male β2-upregulated mice reflects increased Sec24D recruitment to existing ERES, which may facilitate improved ER protein export.

We next observed that despite differences in Sec24D-ERES modification, treatment of β2-upregulated male mice with DHED recapitulated the neuroprotective effect that was previously observed only in female β2-upregulated mice (Figures 2 and 3). Importantly, this effect was confirmed in DHED-treated β2-upregulated male mice in multiple readouts, including a reduction in apomorphine-induced rotations (Figure 2), preservation of DA neurons in the SNc and DLS (Figures 3 and 4), and a reduction in astrocytic reactivity in the SNc (Figure 5). Together, these findings strengthen our hypothesis of estrogen and β2-upregulation as a neuroprotective strategy.

Notably, there are several possible cellular mechanisms mediated by Sec24D-ERES upregulation that may be underlying the observed neuroprotective effect. First, it is plausible that the generally increased export of nAChRs out of the ER provides enough of a reduction in ER protein burden to suppress the ER stress response and steer DA neurons away from ER stressed-induced neurodegeneration. α4 and β2-contaning nAChRs are heavily present in the ER of SNc DA neurons of mice (Commons 2008; Hill et al. 1993), therefore, neuroprotection may be a direct result of decreased accumulation of these proteins within the ER via increased export through ERES.

Alternatively, it is also possible that Sec24D-ERES upregulation mediates neuroprotection via an activating effect on autophagic flux, which can also mitigate protein accumulation. We observed that in β2-upregulated male mice, administration of DHED augments autophagic flux (Figure 7A and 7B) and lysosomal availability (Figure 7C). Notably, past studies have demonstrated that ERES play a crucial role in maintaining efficient autophagic flux by contributing to autophagosome biogenesis (Gómez-Sánchez et al. 2025; Ge et al. 2017; Graef et al. 2013). Specifically, Graef et al. showed that ERES are physically and functionally required to assemble the core autophagy machinery at phagophore assembly sites, while Ge et al. demonstrated that starvation-induced enlargement of ERES drives coat proteins to relocate to the ERGIC, which generates membrane precursors for LC3 lipidation. Studies by Gomez-Sanchez et al. characterized the molecular drivers of this mechanism further by showing that phagophore-ERES membrane contact sites are established by the autophagy-regulating proteins TRAPIII and Atg2, which activate downstream synthesis of lipids to elongate the phagophore. Based on these studies, we hypothesize that the enhanced autophagic flux observed in DA neurons of DHED-treated β2-upregulated male mice in our current study is a direct result of the ERES upregulation that occurs in this treatment group. Specifically, we postulate that an increased content of Sec24D inner coat proteins facilitates enhanced autophagic flux by increasing the amount of substrate available for phagophore elongation and autophagosome development.

Alternatively, the observed increase in DA neuron ERES may also be facilitating upregulated selective autophagy of the ER via ER-Phagy (Wu et al. 2026). Interestingly, recent studies have shown that in response to protein aggregation and the ER stress response, elongating phagophore membranes can bind to ER-phagy receptors in the ER, facilitating enclosure of the ER fragments into a mature autophagosome destined for lysosomal fusion (Wilkinson 2019). In a separate study, it was revealed that cargo proteins recruited to ERES colocalize simultaneously with ERES inner coat proteins Sec23 and Sec24 along with autophagy mediators LC3B, and p62 (Omari et al. 2018). Whether the association between SNc neuroprotection and increased autophagic flux in DHED-treated β2-upregulated male mice is driven by either, or both, of these mechanisms warrants further investigation.

In animal models and humans, PD is characterized by reactive astrogliosis and microglial activation (Rocha et al. 2025; Mills et al. 2025; Booth, Hirst, and Wade-Martins 2017; Joers et al. 2017). Therefore, our finding of a reduction in GFAP reactivity in the SNc of DHED-treated β2-upregulated male mice compared to vehicle-treated male mice serves as additional confirmation of a neuroprotective effect in the treatment group. However, whether these changes are indicative of a direct effect of β2* nAChR upregulation and 17β-estradiol on astrocyte reactivity, or whether these changes are a downstream effect of neuronal resilience leading to a decreased release of gliosis-inducing factors, has not yet been determined. Past literature suggests that both possibilities may be at play, as astrocytes are highly sensitive to neuron-originated proteotoxic insults during neurodegeneration (Wang and Ye 2021; Lull and Block 2010). Therefore, further elucidation of the effect of increased brain estrogen and β2* nAChR upregulation on astrocytes is needed.

In each of our experiments, we utilized DHED as a brain-selective estrogen precursor molecule to test the effect of combining brain estrogen with genetically encoded β2* nAChR upregulation in the context of a mouse 6-OHDA model of PD. Importantly, we selected DHED as the mode of estrogen supplementation rather than 17β-estradiol because this drug has a high potential for translational applicability. As a brain-selective molecule, administration of DHED greatly reduces the risk of off-target effects, such as peripheral hyperestrogenism. In a previous study by Prokai et al., it was found that while the molecule is converted to 17β-estradiol in central nervous system tissue, it did not raise levels of estrogen in the uterus and did not induce uterine hypertrophy in ovariectomized female rats (Prokai et al. 2015). Furthermore, administration of DHED successfully increased brain 17β-estradiol in male 3K transgenic mice (Rajsombath et al. 2019). Given these prior studies, our observation that administration of DHED to male mice with upregulated β2* nAChR is protective in a mouse PD model highlights a novel combination with a potential for higher safety and tolerability in both sexes. Thus, future studies will measure the safety, tolerability, and efficacy of a formulation that combines brain-selective estrogen with pharmacological β2* nAChR chaperoning in an *in vivo* PD model.

Overall, our study demonstrates that in a 6-OHDA mouse model of parkinsonism, administration of brain-selective estrogen to males with constitutive β2* nAChR upregulation results in Sec24D-ERES remodeling and increased autophagic flux, preservation of SNc DA neurons, suppression of astrocyte reactivity, and a decrease in parkinsonian motor phenotypes. Notably, these findings recapitulate our previous observation of β2* nAChR upregulation protecting SNc DA neurons in adult female mice, which reinforces our working hypothesis of brain selective estrogen and β2* nAChR upregulation serving as an effective combination for SNc DA neuron preservation during clinical PD in men and in post-menopausal women.

## Acknowledgements

We thank the Texas A&M Institute for Genomic Medicine (TIGM) for their help with genotyping and maintaining the β2-upregulated transgenic mouse colonies. We thank the Integrated Microscopy and Imaging Laboratory at the Texas A&M University Naresh K. Vashisht College of Medicine (RRID:SCR_021637). This work was supported by NIH/NINDS R01 NS115809 to RS, and a predoctoral NIH/NINDS fellowship F30 NS141487 to RCG.

## Author Contributions

R.C.G. and R.S. designed research; R.C.G., G.P., L.K., M.Z., A.A., and K.S. performed research; R.C.G., L.K., M.Z., A.A., K.S., E.T., and K.G. analyzed data, R.C.G. and R.S. wrote the manuscript.

